# A geometry-inspired method to estimate within-network synchronization from functional Magnetic Resonance Imaging data

**DOI:** 10.64898/2026.12.17.774812

**Authors:** Peter Fransson, William Hedley Thompson, Jörgen Rosén, Marika Strindberg

## Abstract

Quantifying time-resolved synchronization within large-scale brain networks is central to contemporary functional neuroimaging, yet most phase-based approaches emphasize pairwise relationships or local summaries rather than the collective phase organization of all parcels within a network. In this work, we introduce a geometry-inspired method for estimating within-network synchronization from instantaneous phase fMRI data. Based on a von Mises Mixture Modeling (vMMM) framework, we derive time-resolved estimates of within-network synchronization in a large cohort of participants from the Human Connectome Project during a working memory task and resting-state conditions. For each network and at each point in time, the vMMM framework evaluated candidate fits using uniform, unimodal, bimodal and trimodal mixtures of von Mises distributions, with optimal model selection determined by the Bayesian Information Criterion (BIC). We demonstrate that, across participants, within-network phase distributions in the visual, somatomotor, dorsal attention, and ventral attention networks are optimally described in roughly equal proportions by unimodal and bimodal fits during baseline, but shift during working memory task blocks to being predominantly described by a unimodal distribution, reflecting an increase in within-network synchronization. A weaker transition from bimodal/unimodal phase configurations to unimodal distributions was observed in the frontoparietal and default mode networks. Within-network synchronization in the limbic and basal ganglia and thalamic networks remained largely unaffected by task demands. During resting-state, network-specific phase distributions exhibited stationary profiles, maintained primarily in uniform, unimodal or bimodal configurations. We discuss the methodological applicability, potential limitations and biological interpretability of von Mises Mixture Modeling of within-network synchronization based on fMRI data.

## Introduction

Studies of time-resolved brain connectivity are increasingly conducted in the context of large-scale networks defined by brain parcellation schemes and atlases (e.g., Desikan et al., 2006; Power et al., 2011; Jenkinson et al., 2012; Fan et al., 2016; Schaefer et al., 2018). Although no single parcellation is universally optimal (Eickhoff et al., 2018), atlas-based network definitions have become a standard framework for functional neuroimaging. This development has been reinforced by efforts to standardize parcellations (Lawrence et al., 2021), evaluate cross-atlas generalizability (Ciric et al., 2022), and establish a common nomenclature for large-scale brain networks (Uddin et al., 2023). As a result, there is growing interest in methods that characterize not only functional interactions between individual parcels, but also the moment-to-moment changes in the internal functionality of predefined functional networks.

One attractive way to study such dynamics is through the instantaneous phase of the fMRI signal. Phase-based measures have a long history in electrophysiology and have more recently been adapted for time-resolved fMRI connectivity analysis (Lachaux et al., 1999; Glerean et al., 2012; Omidvarnia et al., 2016; Pedersen et al., 2018; Honari et al., 2021; Honari & Lindquist, 2022; Strindberg and Fransson, 2026). Most existing approaches quantify synchronization through pairwise phase similarity or summarize local phase relationships, such as with the phase-locking value and related extensions (Lachaux et al., 1999; Aydore et al., 2013; Vasudeva et al., 2022). Although informative, pairwise measures do not explicitly characterize the collective phase arrangement of all parcels within a predefined network at a given time point. A network-level metric is therefore needed to determine whether an ensemble of parcel phases is dispersed uniformly or organized into one or more clusters on the unit circle.

The methodological novelty of this study lies in using von Mises mixture modeling to characterize the complete within-network phase ensemble at each time point, rather than reducing phase organization to pairwise similarity or a single mean-resultant measure. The modeling framework presented in this work distinguishes uniform, unimodal, bimodal, and trimodal configurations and thereby captures multiple forms of collective phase organization within predefined brain networks. We apply the framework to working memory task and resting-state fMRI data from the Human Connectome Project to examine how within-network phase organization changes with task demands.

## Methods

The methodological workflow consisted of four main steps. First, we selected task-based and resting-state fMRI datasets from the Human Connectome Project and extracted parcel-wise time series using combined cortical and subcortical atlas-based network definitions. Second, we obtained narrow-band signal components using Variational Mode Decomposition (VMD) and computed the instantaneous phase of each parcel time series. Third, we employed a von Mises Mixture Model (vMMM) to estimate within-network synchronization at each time point. Specifically, the vMMM determines whether the instantaneous phase ensemble is best fitted by a uniform distribution or a combination of distinct circular components on the unit circle. Finally, we evaluated empirical results against phase-shuffled surrogate data to determine whether observed synchronization patterns exceeded chance expectations.

### fMRI data

fMRI data from the Human Connectome Project (HCP) Young Adult 1200-participant re-processed release (August 2025) were used in this study (Glasser et al., 2016; Uğurbil et al., 2013; Van Essen et al., 2013). The Washington University institutional review board approved the data collection, and informed consent was obtained from the participants. Initially, all participants with complete 3T task data were included in the image pre-processing pipeline. In this paper, we focus on the working memory (WM) task (Barch et al., 2013) and resting-state data.

For the working memory task, fMRI data were acquired twice, first with right-to-left (RL) and then with left-to right (LR) phase-encoding. For resting-state, fMRI data from the “REST1 RL” run was used. Participants with excessive head motion, defined as peak framewise displacement root-mean-square greater than 0.5 mm, were excluded. After motion censoring, working memory task data remained from 620 participants in the RL run and 599 participants in the LR run. For the resting-state run, data from 647 participants remained.

The working memory experiment employed a variant of the n-back paradigm in which 2-back and 0-back blocks (each block consisted of a 2.5 s instruction cue followed by ten 2.5 s trials, yielding a total block duration of 27.5 s) were interleaved with baseline epochs (15 s duration). Each fMRI run contained eight task blocks (four 2-back and four 0-back), with each block consisting of trials featuring visual presentations of one of four stimulus categories: “faces”, “body parts”, “tools”, and “places”. Additional details regarding the working memory paradigm are provided in Barch et al. (2013). For the primary analysis, we used the ‘RL’ working memory fMRI run. Replicability analyses were subsequently performed using the ‘LR’ sessions, with the results reported in the Supplementary Material.

Whole-brain echo-planar imaging was performed at 3T using a 32-channel head-coil with the following acquisition parameters: repetition time (TR) = 720 ms, echo time (TE) = 33.1 ms, flip angle = 52 deg, in-plane field-of-view (FOV) = 208 x 180 mm, 72 slices, 2.0-mm isotropic voxels, and a multi-band acceleration factor of 8. Further information on the MR acquisition parameters can be found in Ugurbil et al. (2013).

### Image preprocessing and parcellation

Minimally preprocessed volume-based HCP data were used, and no additional preprocessing steps were applied (Glasser et al., 2013). The HCP preprocessing pipeline included gradient unwarping, spin-echo (“SEBASED”) intensity bias field correction, nonlinear registration to MNI reference space using the FSL tool FNIRT, intensity normalization, and multi-run FIX denoising (Barch et al., 2013; Glasser et al., 2013). For cortical parcellation, we used the Schaefer 400-region-of-interest (ROI) parcellation partitioned into 7 canonical networks (Schaefer et al., 2018). Subcortical structures were delineated by adding the subcortical component of the Human Brainnetome Atlas (Fan et al., 2016) to include the thalamus, basal ganglia, hippocampus, and amygdala, resulting in 436 parcels. With this combined scheme, hippocampal and amygdala parcels were assigned to the limbic network, whereas the thalamus and basal ganglia were treated as separate subcortical networks. Thus, our analysis evaluated nine distinct networks: Visual (VIS, 61 parcels), Somatomotor (SM, 77 parcels), Dorsal Attention (DAN, 46 parcels), Ventral Attention (VAN, 47 parcels), Limbic (LIM, 35 parcels), Frontoparietal (FPN, 52 parcels), Default Mode (DMN, 91 parcels), Thalamus (TH, 16 parcels), and Basal Ganglia (BG, 12 parcels). This combined parcellation strategy has been used in previous studies (Strindberg & Fransson, 2026; Fransson & Strindberg, 2023; Strindberg et al., 2021).

### Variational mode decomposition (VMD) of fMRI working memory data and resting-state data

Computing the instantaneous phase of fMRI signals requires narrowband filtering to prevent phase ambiguity and riding waves (Strindberg & Fransson 2026). To meet this requirement, we employed the variational mode decomposition (VMD; Dragomiretskiy & Zosso, 2014) to isolate narrowband fMRI signal components. Multivariate VMD (MVMD, Honari & Lindquist 2022; Lamprou et al., 2024,2025) represents a compelling alternative to VMD by estimating modes across all brain parcels simultaneously. However, we did not employ MVMD in the present study because our goal was to extract mode time series that most faithfully preserved parcel-specific hemodynamic dynamics. Parcel time series were first bandpass-filtered using a 4th-order Butterworth filter (0.01-0.15 Hz) to minimize contamination from low-frequency respiratory artifacts. To mitigate boundary artefacts arising from the infinite-length assumption underlying the Hilbert transform (see below), bandpass filtering, and VMD, signals were padded at both boundaries with 100 time points using the Iterative Amplitude Adjusted Fourier Transform (IAAFT) algorithm prior to signal processing (Strindberg & Fransson, 2026). The VMD algorithm was configured to extract two intrinsic mode functions (IMFs), designated as the “slow” and “fast” modes. Task-related BOLD signal power for the working memory experiment was distributed across both modes (Fig. 1A), with spectral peaks observed at multiple frequencies. However, the majority of the experimentally induced BOLD signal power was captured by the slow VMD mode (shown in magenta in Fig. 1A). A similar division between the slow and fast VMD was obtained for the resting-state data.

**Figure 1.**
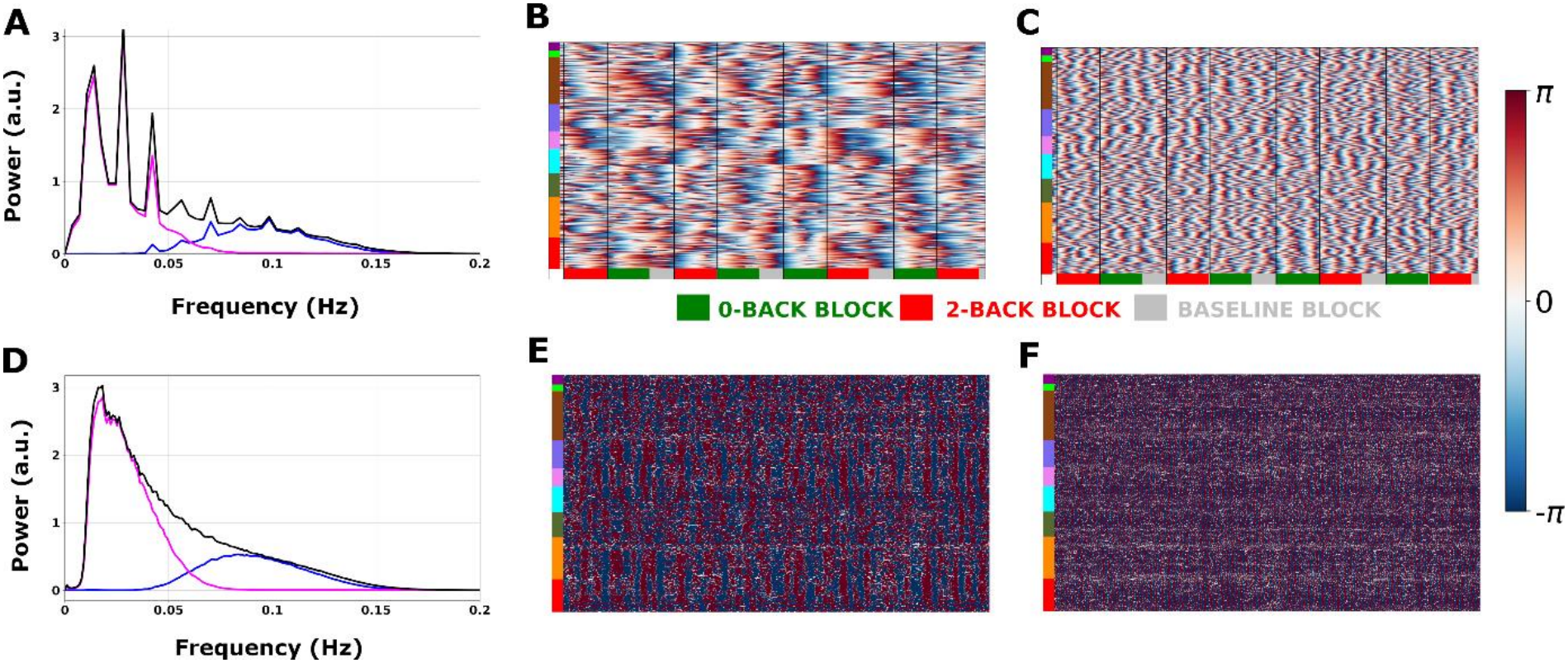
Power spectra and instantaneous phase maps for the working memory (WM) task (panels A, B and C) and resting-state (panels D, E and F) derived from fMRI data after variational mode decomposition (VMD) of the bandpass-filtered data. Power spectra (A, D) of the bandpass-filtered BOLD signal (passband: 0.01–0.15 Hz) are shown in black, with the faster VMD mode shown in blue, and the slower mode in magenta. The temporal evolution of the instantaneous phase at the parcel level for the slower VMD mode is shown in panels B and E (single participant). The corresponding faster VMD mode is shown in panels C and F. Colors along the vertical axis in panels B, C, E and F denote networks: red – Visual, orange – Somatomotor, olive green – Dorsal attention, cyan – Ventral attention, magenta – Limbic, blue – Frontoparietal, brown – Default Mode, light green – Basal Ganglia, and purple - Thalamus network.

### Instantaneous Phase Computation

The instantaneous phase *θ*(*t*) of each parcel signal was extracted via the Hilbert transform of the bandpass-filtered and VMD-decomposed data. Illustrative phase trajectories from a single participant during the working memory tasks are shown in Fig. 1B (slow VMD component) and 1C (fast VMD component). Similarly, an example of phase trajectories obtained during resting-state is shown in Fig. 1E (slow VMD component) and Fig. 1F (fast VMD component).

### Surrogate data

To evaluate the null hypothesis that the observed results could arise from random processes, the within-network synchronization estimates described below were also computed using surrogate phase data (Lancaster et al., 2018; Miller et al., 2018; Thompson and Fransson, 2015). Phase shuffling preserves the power spectrum of the original signal while destroying the temporal ordering of phase relationships. The resulting surrogate distributions were used to establish reference thresholds for interpretation.

### Classification of circular modularity via von Mises Mixture Models (vMMM)

A von Mises mixture model is a probabilistic model for multimodal circular data in which the observed phase angles ***θ*** = {*θ*_1_, *θ*_2_, … , *θ_N_*} are generated by a finite mixture of *K* von Mises components (Mardia & Jupp, 2000). In this work, we propose to use von Mises Mixture Models to model ensembles of instantaneous phase fMRI data, exemplified in Fig. 2. To find the optimal combination of von Mises distributions to fit the data, we employed the Expectation Maximization (EM) framework. A detailed account of the EM algorithm in the context of von Mises Mixture Modeling is given in Banerjee et al., 2005 (see also Canolty et al., 2012 for applications in neurophysiology). Each component in the model is characterized by a mean direction, a concentration parameter, and a mixture weight. Each individual component *k* ∈ {1, … , *K*} is governed by a von Mises probability density function (PDF):

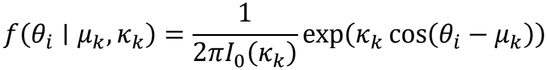

**Figure 2.**
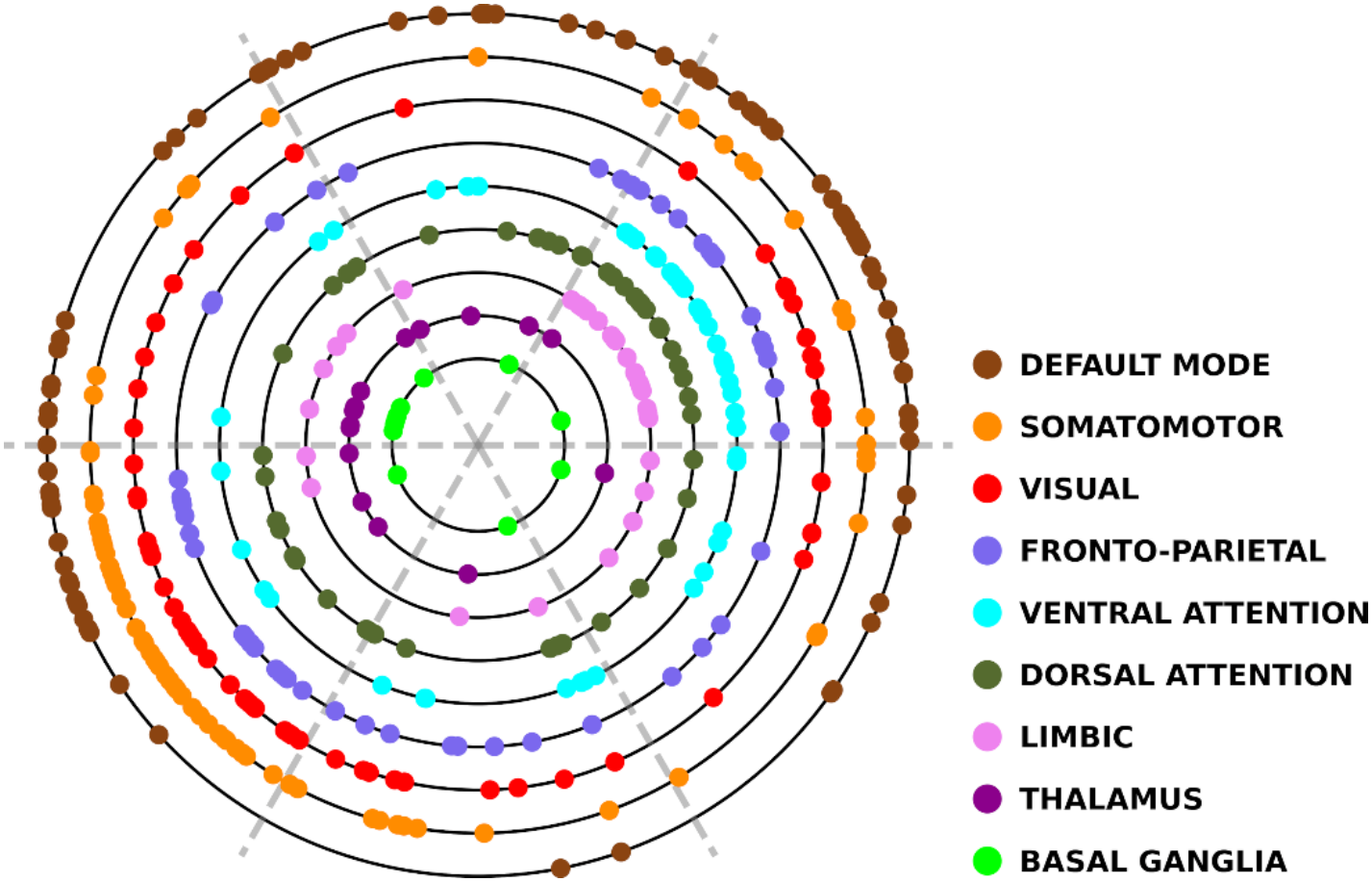
Illustrative snapshot of instantaneous phase fMRI data (single subject) during the working memory task projected onto the unit circle. The radius is arbitrary (but set to 1 in the model). Here, the radii for all networks except the default mode network were reduced for illustrative purposes (i.e. concentric circles).

where *μ_k_* ∈ [0,2*π*) is the mean direction of component *K*, *κ_k_* ≥ 0 is the concentration parameter (the density approaches a uniform distribution when *κ* → 0 and a narrow Gaussian for *κ* → ∞), and *I*_0_(*κ_k_*) is the modified Bessel function of the first kind of order zero. The marginal PDF for an observation *θ_i_* is a weighted sum over all *K* components:

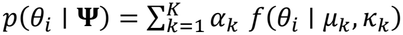

where **Ψ** = {*α*_1_, … , *α_K_*, *μ*_1_, … , *μ_K_*, *κ*_1_, … , *κ_K_*} represents the complete parameter set and *α_k_* are the mixture weights satisfying ∑_*k*=1_^*K*^ *α_k_* = 1 and *α_k_* ≥ 0.

To classify the instantaneous phase distribution within each network as uniform, unimodal, bimodal, or trimodal, we fitted a von Mises Mixture Model (vMMM) by expectation maximization at every time point. For each network and each time-point, observed phase angles ***θ*** were fitted with candidate models comprising k = 0, 1, 2, or 3 components, where k = 0 denotes the uniform model and k = 1–3 denote unimodal, bimodal, and trimodal mixtures of von Mises distributions.

To select the optimal number of mixture components, candidate models (*K* ∈ {0,1,2, … }) were evaluated using the Bayesian Information Criterion (BIC). Note that in the case of a uniform circular distribution (k = 0), which represents the absence of a preferred direction on the unit circle, the PDF is a constant:

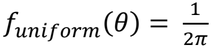

Because it has no estimated parameters, its log-likelihood can be evaluated directly without the Expectation-Maximization loop. As a starting point for the EM algorithm (for k >0), we initialized the model parameters as 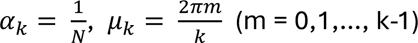 and *κ_k_* = 2 for all k. To avoid that every component is evaluated with identical probability densities, in the first Expectation step in the EM algorithm a small random perturbation to the *μ_k_* were added. Note that when the sample size N is small, the maximum likelihood estimate of *κ* overestimates the true concentration parameter. To correct for this positive small-sample bias (N < 15, applicable for the Basal Ganglia network, 12 parcels), we used the bias-corrected estimates of *κ* (Best & Fischer, 1981; Marida & Jupp, 2000).

Nevertheless, the networks investigated here are relatively small in size (range: 12–91 parcels), a constraint that must be considered when assessing the statistical properties of the vMMM framework. For standard brain parcellation schemes, there is an inherent risk that conventional Expectation-Maximization (EM) and BIC model selection may overestimate the true number of phase distribution components (e.g., selecting *K* = 2 instead of *K* = 1, or *K* = 3 instead of *K* = 2). Caution is warranted in these regimes for two primary reasons. First, a single von Mises distribution with moderate concentration may exhibit finite-sample skewness, causing an unconstrained 2-component mixture model to split the data into a bimodal distribution with two overlapping components with a small angular separation, |*μ*_1_ − *μ*_2_|. Second, for a 2-component mixture, the log-likelihood evaluated during the EM procedure benefits from fitting five free parameters to a relatively small sample of parcel phases, a parameter-to-sample ratio that becomes even less favorable in the 3-component case (*K* = 3, eight free parameters). To mitigate the risk of over-parameterization and bias toward higher component counts, we applied a circular extension of Ashman’s *D* criterion (Ashman et al., 1994). This metric evaluates whether the angular separation between component means is sufficiently large relative to their angular dispersions to justify distinct modal clusters rather than a single skewed distribution. For a *K*-component circular mixture to represent *K* genuinely distinct modes rather than splitting one or two peaks, every distinct pair of components (*i*, *j*) with 1 ≤ *i* < *j* ≤ *K* must satisfy the separation criterion:

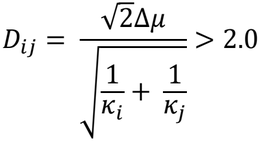

where

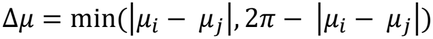

is the shortest angular distance on the unit circle.

An example of vMMM applied to a single ensemble of instantaneous BOLD phase data is given in Fig. 3 (visual network, 61 parcels, single subject, slow mode). We note from the example that the bimodal model had the lowest BIC and was therefore selected as the preferred representation of the visual network phase ensemble. Although the trimodal model achieved the highest log-likelihood value, its additional parameters incurred a larger BIC penalty, yielding a higher BIC value than the bimodal model. Additionally, the separation between peaks in relation to their widths was too small according to the Ashman’s circular criterion for the trimodal model.

**Figure 3.**
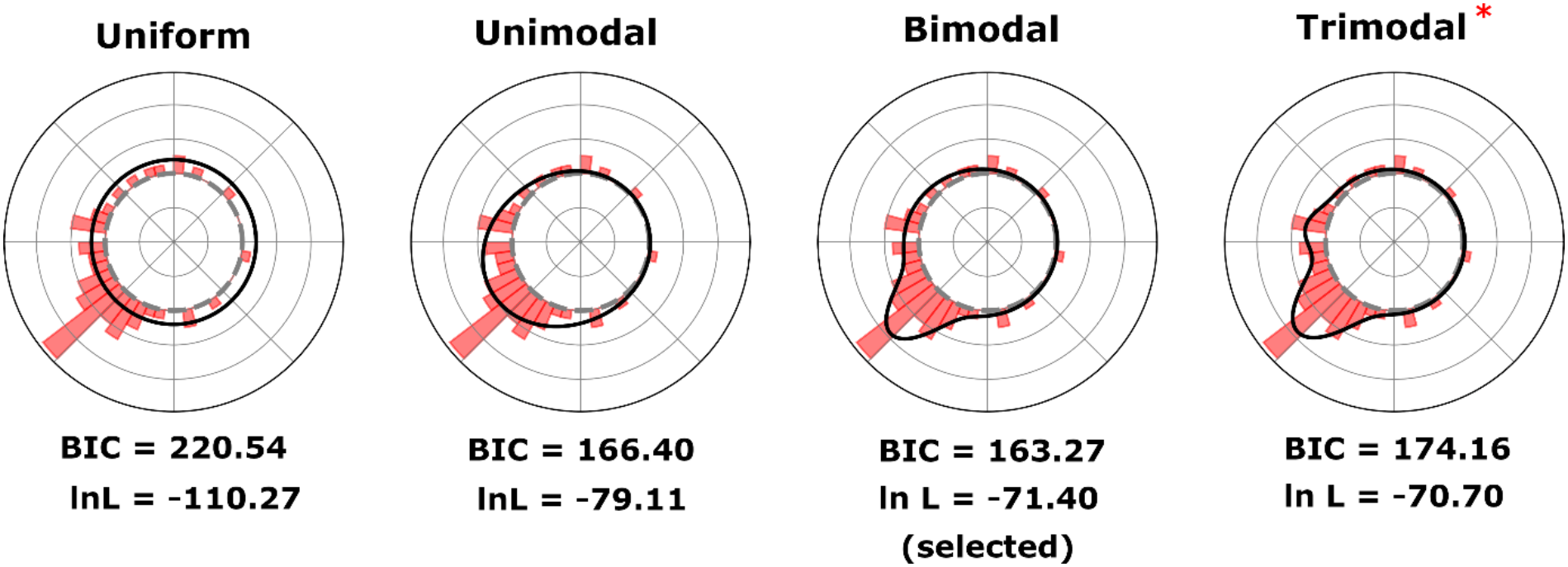
Results from applying the von Mises Mixture Model (vMMM) on the visual network (61data points drawn from a single subject at a single point in time, slow mode, working memory task) for the range of k = {0,1,2,3} = {Uniform, Unimodal, Bimodal, Trimodal}. Uniform (k=0): ln ℒ = -110.27, BIC = 220.54; Unimodal (k=1): ln ℒ = -79.11, BIC = 166.40,α = 1, κ = 1.82, μ = 3.63 radians; Bimodal (k=2): ln ℒ = -71.40, BIC = 163.27, α= {0.58, 0.42}, κ = {1.18, 21.52}, μ = {3.25, 3.91} radians and Trimodal (k= 3): ln ℒ = -70.70, BIC = 174.16, α = {0.10, 0.39,0.51}, κ = {24.56, 0.72, 16.49}, μ = {2.99, 3.08, 3.89} radians. The von Mises mixed probability density function is drawn in black. ln ℒ = log likelihood. The red asterisk denote that the circular Ashman’s D criterion were not fulfilled (D < 2.0).

## Results

### Working memory task fMRI data

A snapshot example of single-subject vMMM results for network-specific phase ensembles is shown in Fig. 4 across four time points (t1, t2, t3 and t4, see figure caption) during the WM task. Across these selected snapshots of within-network phase synchronization, the majority of network phase ensembles were best fitted by either a unimodal or bimodal mixture of von Mises distributions. Specifically, the visual, somatomotor, dorsal attention, and the default mode networks were best fitted by either unimodal or bimodal vMMM across all time points. In contrast, a combination of uniform, unimodal, and bimodal vMMM fits were observed for the ventral attention, frontoparietal, basal ganglia, and thalamic networks. Phase ensembles within the limbic network were consistently best characterized by a uniform distribution across all time points, indicating a lack of structured phase alignment. Notably, no phase ensembles were optimally characterized by a trimodal mixture of von Mises distributions for the selected time points and participant.

**Figure 4.**
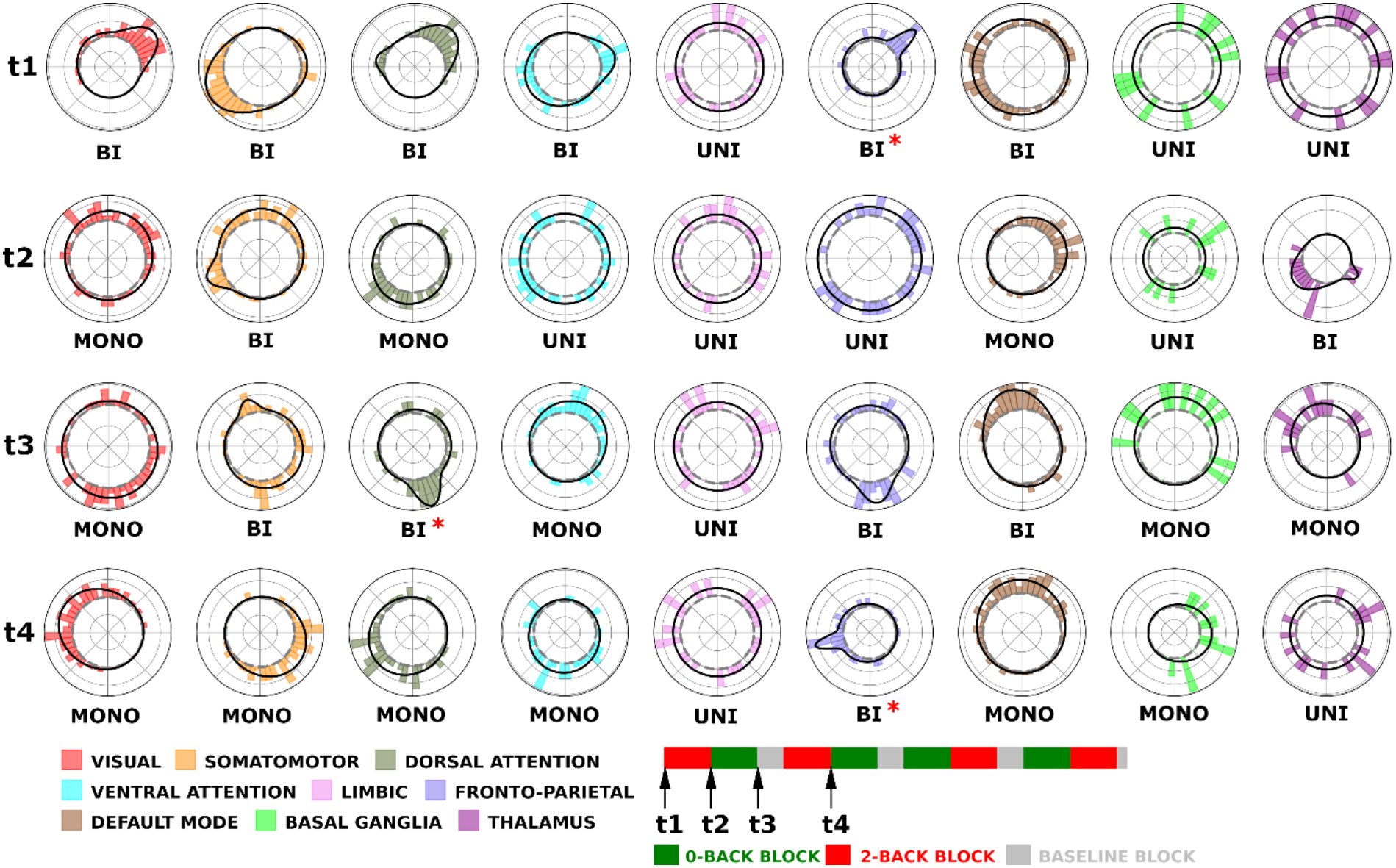
Example of circular phase distribution and synchronization at four selected time points during the working memory task for all nine networks (single subject). The best fit vMMM probability density function is depicted in black. (UNI = Uniform, MONO = Mono/Uni-modal, and BI = Bimodal). Note that the three bimodal phase distributions (dorsal attention and frontoparietal networks) marked with red asterisks had their peaks insufficiently separated relative to their widths (circular Ashman’s D criteria < 2.0). Accordingly, these phase distributions were relabeled as unimodal (mono) before the final analysis.

Cohort-level results for the slow (VMD) mode data are presented in Figs. 5 and 6, revealing several notable observations. Across a large majority of time points and across participants, within-network synchronization is optimally described by uniform, unimodal or bimodal mixtures of von Mises distributions. Only a small fraction of the slow mode data was best fitted by a trimodal mixture, typically accounting for less than 5% of all subjects across networks (Fig. 5). During task performance, we observed a pronounced increase in unimodal phase distributions accompanied by a concomitant decrease in bimodal distributions across most networks, with the exception of the thalamic, basal ganglia and limbic networks. This baseline-to-task transition was particularly marked in the visual and dorsal attention networks where up to 60-90 % of all participants favored a unimodal phase distribution during task blocks. The effect of task performance on phase distribution model selection exhibited notable temporal variability across participants. This inter-individual temporal variability between unimodal and bimodal phase distributions and the underlying task structure is illustrated in Fig. 6, where marked differences in hemodynamic response latency and phase transition lags in relation to onset of task blocks are clearly present. Another notable finding is the predominant selection of uniform phase distributions in the limbic, basal ganglia and thalamic networks, regardless of task performance. Importantly, these three subcortical/limbic assemblies are also the smallest in size (35, 12, and 16 parcels, respectively), which may have constrained or biased parameter estimation during mixture modeling, an issue further elaborated upon in the Discussion.

**Figure 5.**
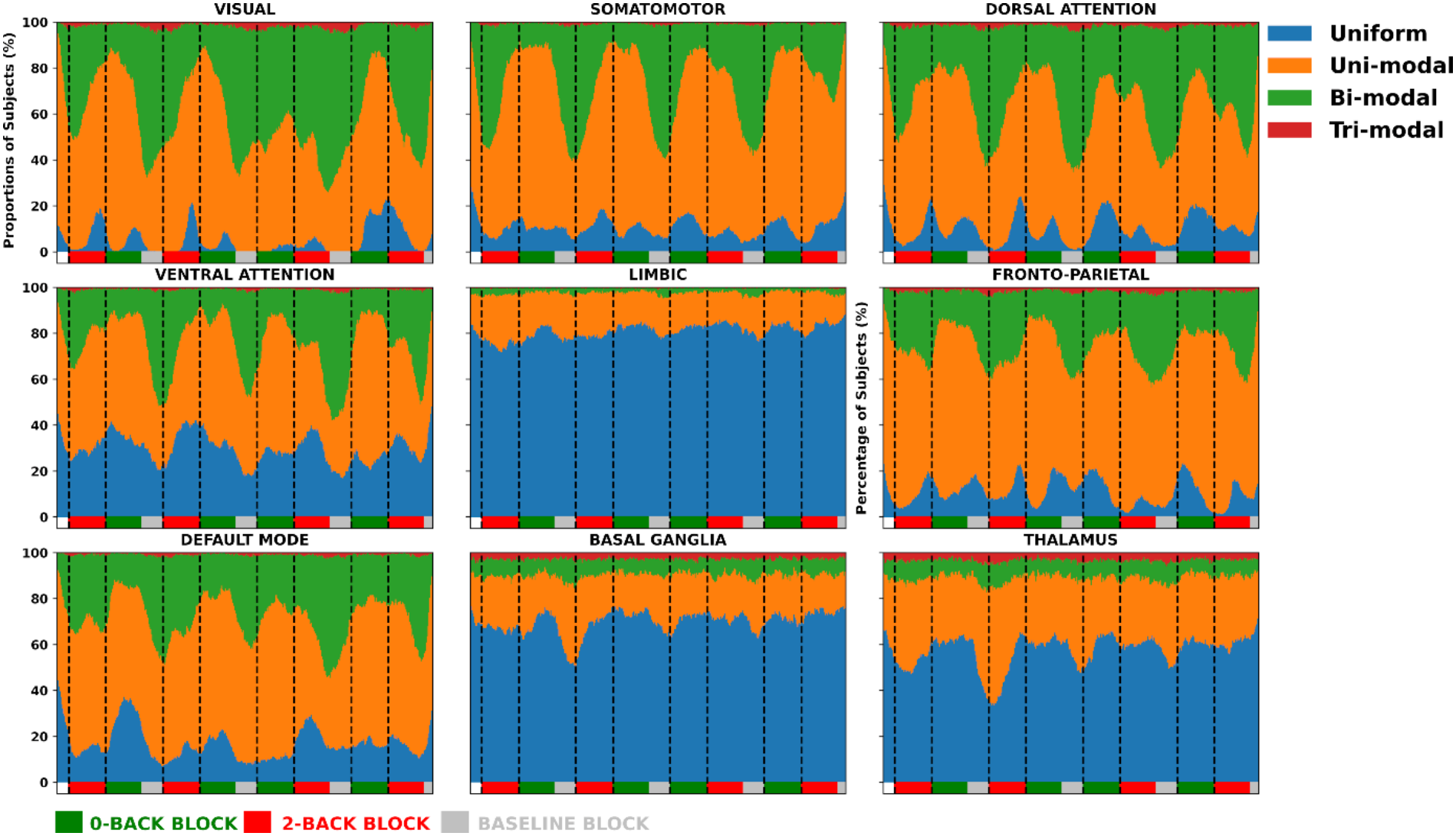
Group-level distributions of within-network phase organization estimated with the vMMM framework during the working memory task (slow VMD mode). For each network and time point, the y-axis shows the proportion of participants whose phase ensemble was classified as uniform, unimodal, bimodal, or trimodal. Task-block and baseline intervals and the color assigned to each model class are indicated in the figure.

**Figure 6.**
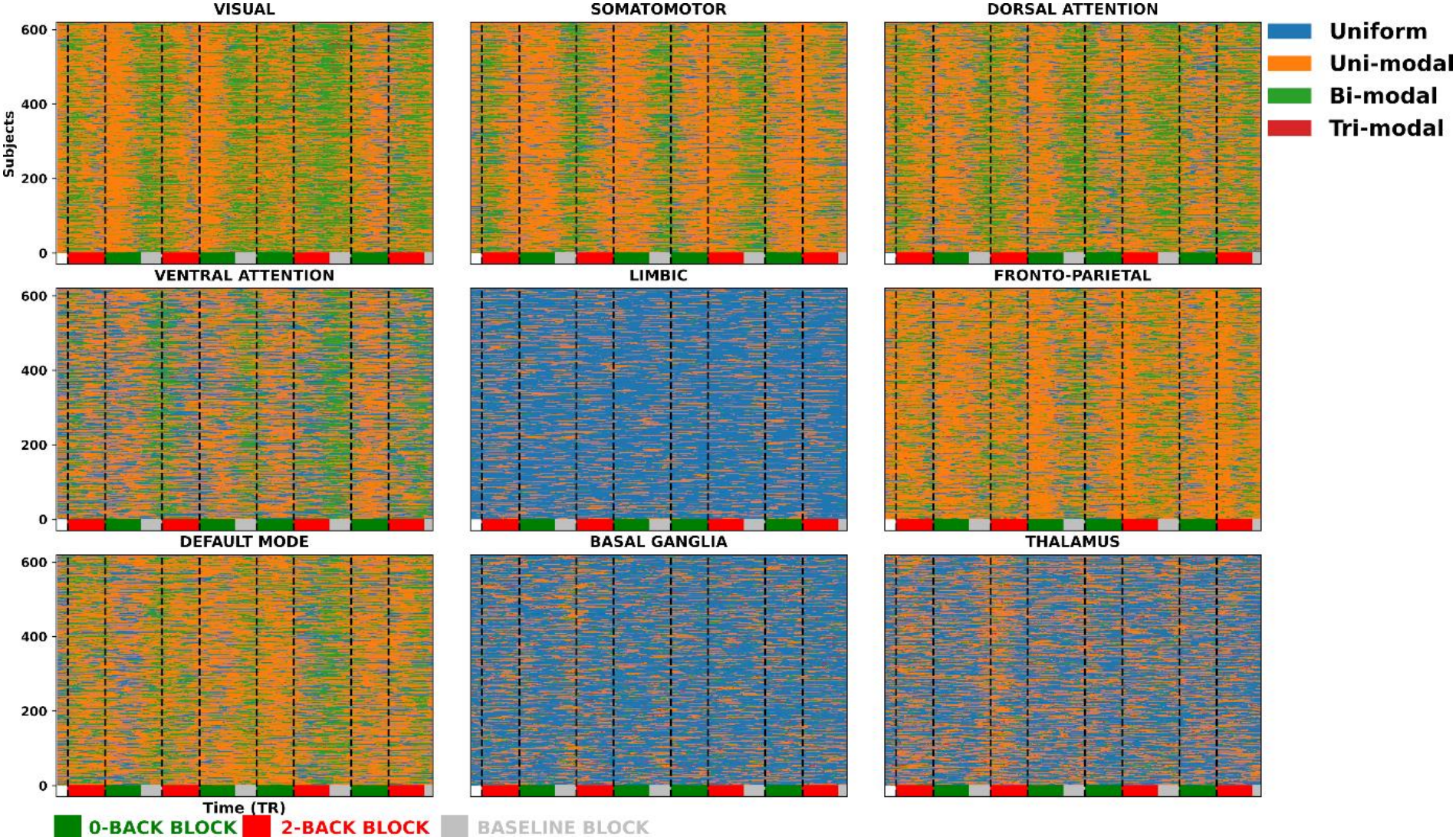
Participant-level within-network phase-organization classes estimated with the vMMM framework during the working memory task (slow VMD mode). Rows represent individual participants, and columns represent successive fMRI time points. Colors indicate whether the phase ensemble at each network-time-point combination was classified as uniform, unimodal, bimodal, or trimodal. Task-block and baseline intervals are indicated in the figure.

These results for the slow VMD mode were to a large extent replicated in the “LR” dataset as shown in Suppl. Fig. S1. Although most of the experimentally induced signal variance was accounted for by the slow VMD mode (Fig. 1A), we also performed an identical vMMM analysis on the fast (VMD) mode data (Suppl. Fig. S2). The vMMM results for the fast mode are characterized by a large dominance of unimodal phase distribution selection, with substantially weaker interactions with task performance compared to the slow mode. Similarly, the fast mode data exhibited a marked preference for uniform phase distributions not only across the limbic, basal ganglia, and thalamic networks, but also across the remaining networks. Taken together, the results shown in Suppl. Fig. S2 suggest that phase ensembles derived from the fast mode data contain considerably less spatial structure and weaker coupling to the task paradigm. As expected, phase-scrambled surrogate data yielded an overwhelmingly strong preference for uniform phase distributions in both slow and fast mode, exceeding 95% across most networks (Suppl. Figs. S3 and S4). Exceptions were observed for the limbic, thalamic and basal ganglia networks, where approximately 5% of participants exhibited modal distributions.

An interesting question is whether systematic differences in the preference for unimodal or bimodal phase distributions relate to working memory load. To address this, we binned time-points into three task categories: 0-back, 2-back and baseline (time-points at the beginning and end of each run were excluded from the baseline category). The binning scheme accounted for the hemodynamic delay by shifting bins borders by 7 TR (≈ 5.0 seconds). This resulted in158 time bins for each of the 2-back and 0-back conditions and 68 bins for the baseline condition. Next, the total count of optimal model selections (uniform, unimodal, bimodal and trimodal) was calculated for each category and network, summed across all participants, and normalized to percentages (Fig. 7). Although the results shown in Fig. 7 align with the dynamic patterns shown in Figs. 5 and 6, this task-binned representation provides a clearer picture of how optimal model class selection depends on cognitive load.

**Figure 7.**
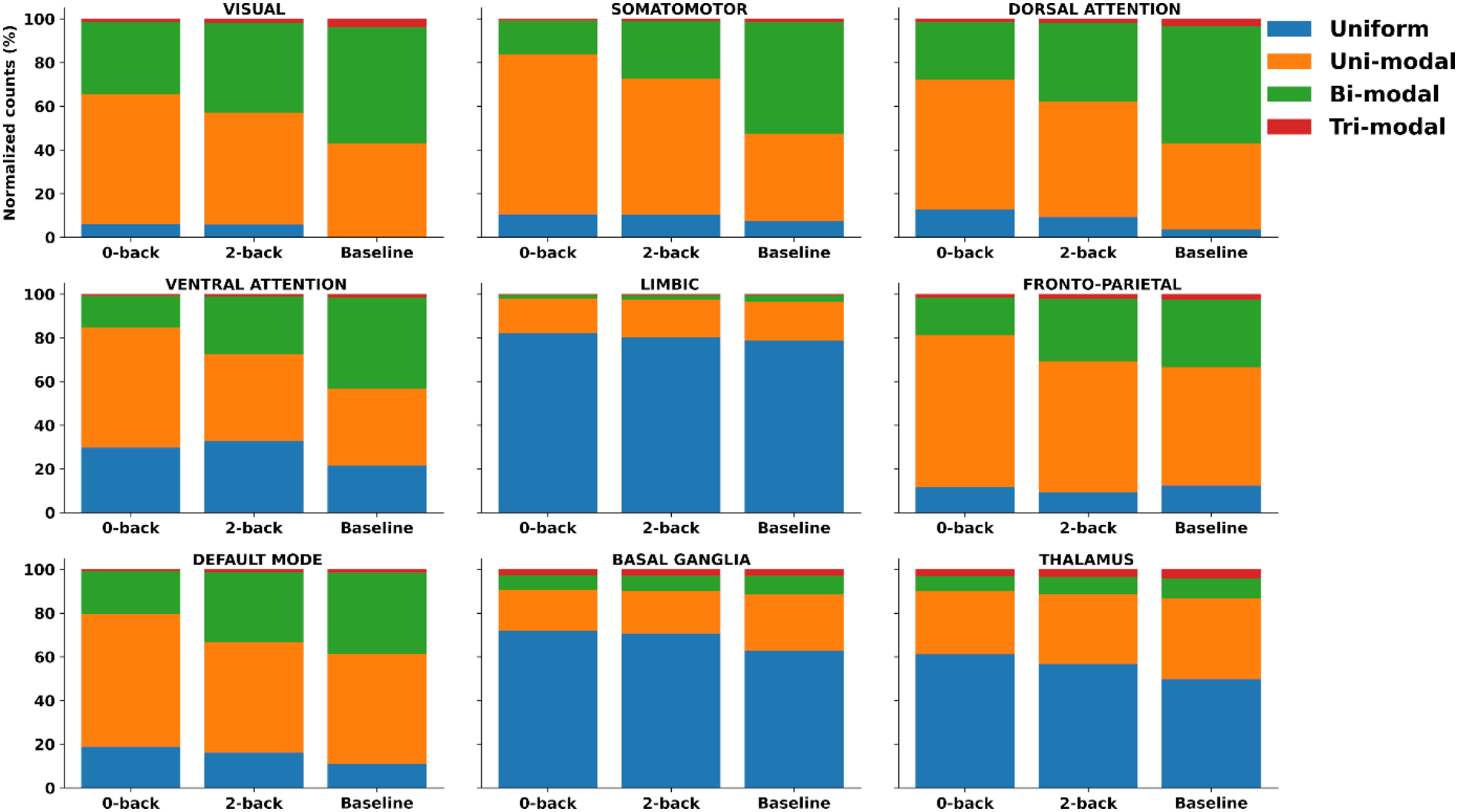
Within-network phase-organization classes estimated with the vMMM framework during the working memory task (slow VMD mode data) sorted by task category (0-back, 2-back and baseline).

Interestingly, the overall pattern of distribution shifts across task conditions was shared across several networks, most prominently in the visual, somatomotor, dorsal attention, ventral attention, and default mode networks. For these networks, the highest prevalence of unimodality occurred during the 0-back task, followed by the 2-back task, and finally the baseline condition. The frontoparietal network displayed a preference for unimodal phase distributions for the 0-back task compared to the 2-back task and baseline condition. Furthermore, across all task blocks and baseline conditions, the limbic, basal ganglia, and thalamic networks consistently maintained a strong preference for uniform phase distributions. These results were largely replicated in the ‘LR’ data set (Suppl. Fig. S5).

### Resting-state fMRI data

The results pertaining to the resting-state data (slow VMD mode) are shown in Fig. 8 (see Suppl. Fig. S6 for fast VMD mode results). When applied to resting-state data, the vMMM framework reveals several noticeable characteristics of within-network synchronization. As expected in the absence of external task demands, the network-specific proportions among uniform, unimodal and bimodal phase distributions remain largely stationary across time. However, across participants, modest peaks in the prevalence of unimodality, accompanied by a concomitant decrease in bimodality, is observed at the beginning and end of the resting-state scan in the visual, somatomotor, dorsal attention, ventral attention, frontoparietal, and default mode networks. Across participants, unimodal and bimodal distribution fits predominated over uniform configurations in the visual, somatomotor, dorsal attention, ventral attention, frontoparietal, and default mode networks throughout the resting-state run. In contrast, the limbic, basal ganglia, and thalamic networks maintained a primary preference for uniform phase distributions, mirroring their behavior observed during task performance. We also note a relatively larger presence of unimodal compared to bimodal phase configurations in all networks except for the limbic, basal ganglia and thalamic networks. A direct comparison across participants relative to the slow mode results suggests that the fast mode resting-state results (Suppl. Fig. S6) show a larger share of unimodal rather than bimodal phase distribution classification in many networks.

**Figure 8.**
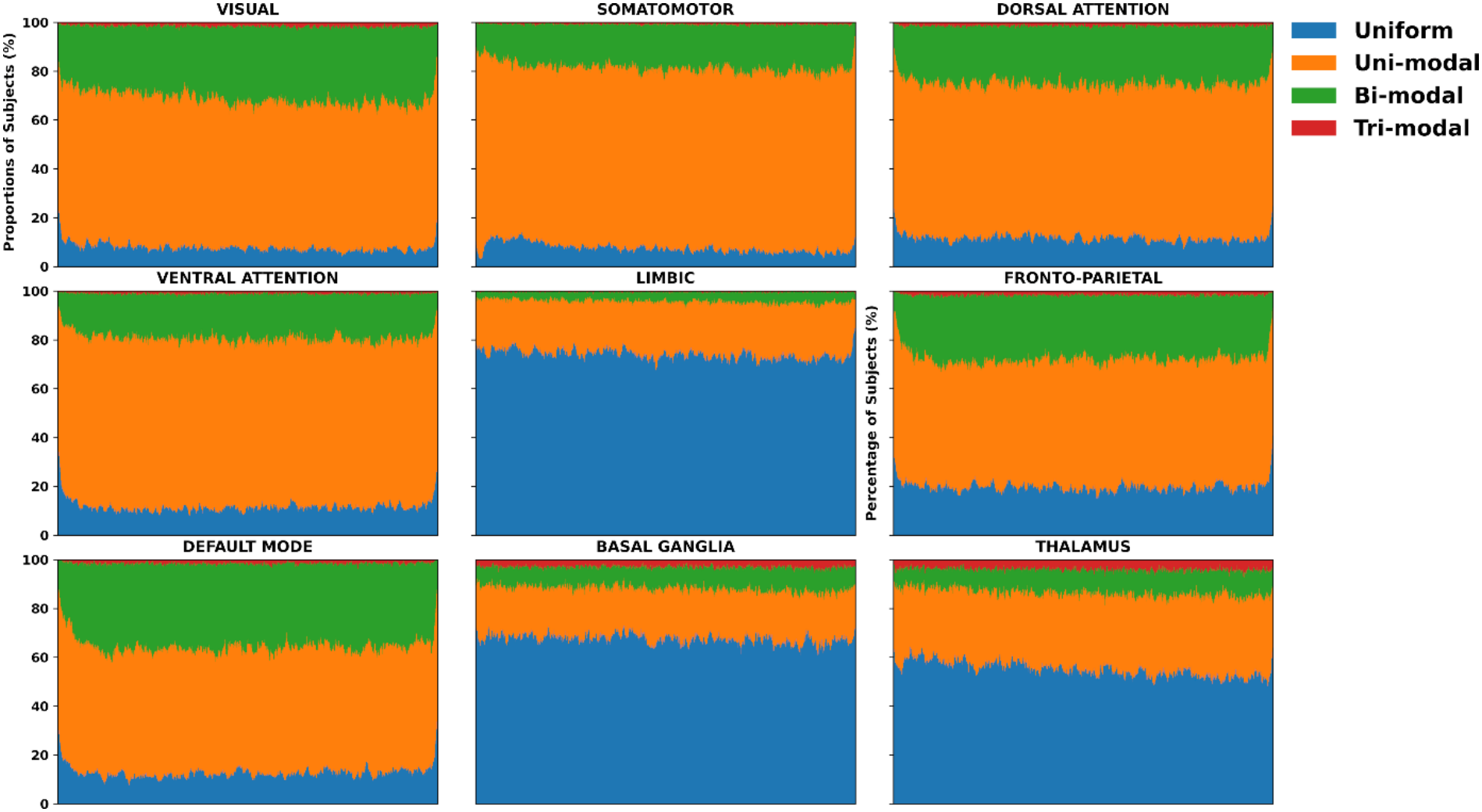
Group-level distributions of within-network phase organization estimated with the vMMM during resting-state (slow VMD mode). For each network and time point, the y-axis shows the proportion of participants whose phase ensemble was classified as uniform, unimodal, bimodal, or trimodal.

## Discussion

In this work, we introduced von Mises Mixture Modeling (vMMM) applied to instantaneous BOLD phase fMRI data, a geometry-inspired framework for characterizing time-resolved phase organization within predefined brain networks. Rather than summarizing pairwise phase relationships alone, vMMM classifies phase dispersion along the unit circle by measuring if and how the collective instantaneous phase configuration of all parcels within a network deviate from a uniform reference distribution. The vMMM framework is thus intended to complement existing phase-based approaches by providing a compact description of collective, network-level phase organization.

### Slow mode within-network synchronization during working memory task

Overall, with the exception of the limbic, basal ganglia, and thalamic networks (and to some extent the ventral attention network), our results for the slow VMD mode data indicate that the vast majority of time-resolved, network-specific phase distributions during the entire working memory task performance are optimally fitted by either a unimodal or a mixture of two von Mises distributions (bimodal). Our finding of a strong increase in preference for unimodal phase distributions during tasks suggests that functional brain networks dynamically shift between cohesive single-cluster alignment and dual-phase subnetworks, rather than exhibiting higher-order multimodal organization or unconstrained phase dispersion during cognitive demand. The strongly increased presence of unimodal at the expense of bimodal phase distributions during tasks suggests that the visually guided task structure is associated with coordinated changes in network-level phase organization across visual and attention-related systems. This interpretation is compatible with prior work linking the dorsal attention network to top-down attentional modulation of visual processing (Vossel et al., 2014) and that n-back paradigms typically engage distributed visual, attention, motor-response, and frontoparietal systems (Owen et al., 2005; Wang et al., 2019).

Although the preference for unimodal phase distributions was elevated during tasks blocks relative to baseline for the visual, somatomotor, dorsal attention, ventral attention and default mode networks, unimodality was unexpectedly more prevalent during the 0-back condition than during the 2-back condition. If cognitive load were the primary driver of with-network phase synchronization, the opposite pattern would be expected. While the difference in unimodal preference between the 0-back and 2-back conditions is modest relative to the baseline shift, and was even smaller, though still detectable, in the replication LR dataset (Suppl. Fig. S5), its origin warrants further investigation. Future work should determine whether this subtle distinction reflects genuine working memory dynamics or stems from potential estimation biases in how the vMMM framework discriminates between unimodal and bimodal states (see below for a discussion of “wide” versus “narrow” von Mises distributions).

### Fast mode within-network synchronization during working memory task

Regarding the fast VMD mode results (Suppl. Fig. S2), it is perhaps not surprising that phase ensembles contained substantially less pronounced time-resolved transitions in model classification. This result is consistent with the observation that the vast majority of experimentally introduced BOLD signal variance resides within the slower VMD mode, with the fast mode displaying only minor and scattered spectral peaks (Fig. 1A). Furthermore, the strong overall preference for uniform distributions (across all networks and participants) indicates that the fast mode data contain considerably less spatial structure and weaker coupling to the working memory task paradigm.

### Slow and fast mode within-network synchronization during resting-state

Time-resolved resting-state phase ensembles (across both VMD modes) were for all networks modelled by either a uniform, unimodal or bimodal mixtures of von Mises distributions. Very few time points and participants were best fitted with a trimodal distribution (0.03%). The vMMM preference for uniform, unimodal or bimodal phase distributions during resting-state was not directly related to differences in participants (see also Suppl. Fig. S7). Across participants, the large majority of time-points were best fitted with a unimodal distribution in the visual, somatomotor, dorsal/ventral attention, frontoparietal and, to a lesser extent, the default mode network. Similar to the working memory results, the limbic, basal ganglia and thalamic phase distributions were during resting-state best fitted by uniform phase distributions. The strong prevalence of unimodal phase distributions (across slow and fast modes) suggests that the visual, somatomotor, dorsal/ventral attention and frontoparietal networks are to a high degree synchronized across all parcels within each network during rest.

### Limbic, basal ganglia and thalamic networks

A consistent theme across both VMD modes (slow and fast) and experimental conditions (task and resting-state) is the strong prevalence of uniform phase distributions in the limbic, basal ganglia, and thalamic networks. As noted in the Methods section, these three assemblies are the smallest among the nine networks examined in this work, with the basal ganglia comprising only 12 parcels. It is therefore likely that the estimation accuracy of the vMMM framework in these networks is constrained by the relative scarcity of phase observations. For small sample sizes (*N* < 15), maximum likelihood estimates (MLE) of the von Mises concentration parameters (*κ*) are systematically overestimated and positively biased. To mitigate this positive bias, we incorporated small-sample bias corrections into our vMMM estimation procedure (Best & Fisher, 1981).

Besides network parcel count, several additional factors may contribute to these findings. Standard fMRI acquisition protocols are optimized primarily for cortical BOLD signal contrast, potentially yielding lower signal-to-noise ratios (SNR) in subcortical structures. Moreover, subcortical regions lie in close proximity to major vascular networks, increasing their susceptibility to physiological artifacts induced by cardiac pulsation and respiration (Addeh et al., 2025). Furthermore, the subcortical parcellation scheme employed here may be too spatially coarse to resolve localized within-network synchronization dynamics. Future work could address these limitations by using ultra-high-field MRI (e.g., 7T) combined with high-resolution subcortical parcellation schemes (Bazin et al., 2020; Tian et al., 2020).

Due to how within-network phase synchronization is estimated in the present work, employing a finer-grained brain parcellation may prove advantageous. Higher spatial resolution provides a larger sample of phase observations per network, which would likely improve the fitting accuracy and parameter estimation of the vMMM. A more fine-grained parcellation scheme would most likely also shed additional light on the question of whether the division between a preference for unimodal or bimodal phase distributions during resting-state (Fig. 8 and Suppl. Fig. S6) is due to internal, within-network differences in functional connectivity or differences in connectivity between individuals (see also discussion below). However, a fundamental trade-off exists between parcel granularity and the signal-to-noise ratio (SNR) per parcel, making the selection of an optimal resolution non-trivial for estimating within-network synchronization. To address this, future work should extend our findings by evaluating finer parcellation schemes, such as the 600-, 800-, or 1000-ROI Schaefer atlas configuration, and performing a comprehensive cost-benefit analysis.

It should be noted that the reliability of our results depends on how well the extracted mode time-series (slow and fast VMD) capture the underlying signal dynamics. The VMD algorithm operates in the Fourier domain and requires the number of intrinsic mode functions (IMFs) to be specified a priori. Selecting more modes than supported by the underlying signal can lead to over-decomposition, wherein genuine signal components are artificially split across multiple modes. Our choice of extracting two modes for the working memory data is supported by the fact that each mode captures distinct signal variability across the power spectrum, with only small frequency overlap between modes (Fig. 1A). On the other hand, extracting two modes for the resting-state data might be sub-optimal given the larger spectral overlap (Fig. 1D). Nevertheless, this two-mode configuration was maintained to facilitate direct comparisons with task-based data. A thorough discussion detailing both the advantages and potential caveats of applying VMD to instantaneous phase fMRI data is provided in Strindberg and Fransson, 2026.

### Limitations

As noted in the Introduction, the framework presented here relies on assigning parcels to predefined brain networks. Implicitly, this approach assumes that large-scale network parcellations capture meaningful aspects of the brain’s functional architecture relevant to cognition and behavior. Although this assumption underlies many neuroimaging approaches in network neuroscience, it is particularly important in the context of von Mises Mixture Modeling of phase modality because the derived parameters directly depend on network membership definitions. Many widely used parcellation schemes are derived from resting-state fMRI data by identifying differences in functional connectivity profiles across cortical regions. While there is increasing consensus that resting-state functional gradients in primary sensory regions are relatively stable across individuals, recent precision-mapping studies have demonstrated substantial inter-individual variability in higher-order associative cortices (Braga et al., 2019; Du et al., 2024, 2025). These findings warrant caution when interpreting group-level results, particularly for association networks such as the default mode network, where individual variability in functional organization may influence synchronization estimates in ways that are difficult to capture without subject-specific network mapping.

Another limitation of the proposed framework is that classifying phase fMRI data into discrete von Mises mixture states does not necessarily capture the full spectrum of within-network phase variance. As illustrated in Fig. 4, a unimodal model classification can encompass either a sharply peaked, narrow von Mises distribution (characterized by a high concentration parameter, *κ*) or a broad, dispersed distribution (characterized by a low *κ* value). The same distinction applies to bimodal fits, where component concentrations and angular separations may vary substantially across time. Although we had in our vMMM analysis pipeline taken precaution to minimize the impact on the results caused by overestimation of modality by including the Ashman Criterion, future work should examine the continuous parameter space of von Mises mixtures in greater detail to disentangle the potential neurobiological and functional relevance of bimodal within-network phase configurations. Moreover, the proposed workflow can, in principle, be extended to estimate between-network synchronization using bivariate von Mises Mixture Models (bvMMM) equipped with directional coupling metrics, possibility derived from diffusion tensor MRI imaging data.

## Conclusions

In summary, we introduced a von Mises Mixture Modeling framework to derive time-resolved estimates of within-network phase synchronization by classifying network-specific instantaneous fMRI phase ensembles into uniform, unimodal, bimodal or trimodal distributions on the unit circle. Applied to large working memory and resting-stae fMRI datasets, the vMMM framework revealed a marked shift from bimodality to unimodality during task performance across several canonical resting-state networks, whereas the limbic, basal ganglia and thalamic networks remained predominantly uniform. Our results indicate that the vMMM framework provides an interpretable network-level description of collective phase organization that complements pairwise phase-based approaches. At the same time, the findings should be interpreted within the methodological limits of phase estimation in sluggish BOLD signals and the dependence of the method on atlas-based network definitions.

## Data and Code availability

Python code to compute von Mises Mixture Models is provided at https://github.com/pgf3/vMMM

## Ethics statement

All analysis and results presented in this study were based on open access data from the Human Connectome Project (HCP).

## Declaration of Competing Interest

None

## Funding

PF was supported by a grant from the Swedish Research Council (grant no. 2020-03288) and the Swedish E-science Research Center (SERC).

## Declaration of the use of AI

During the preparation of this work AI (Gemini, Google) were used to check for spelling, grammar, and for general language editing. The authors reviewed and edited the suggested changes to text.

## Author contributions

**PF**: Conceptualization, Methodology, Visualization, Writing - original draft, Writing – review & editing, Funding acquisition. **WHT**: Conceptualization, Writing - review & editing. **JR:** Conceptualization, Writing - review & editing, **MS:** Conceptualization, Methodology, Writing – review & editing

## Notes

### Competing Interest Statement

The authors have declared no competing interest.

