## Supplementary Material for "A geometry-inspired method to estimate within-network synchronization from functional Magnetic Resonance Imaging data"

### Supplementary Figures, Fransson et al., 2026

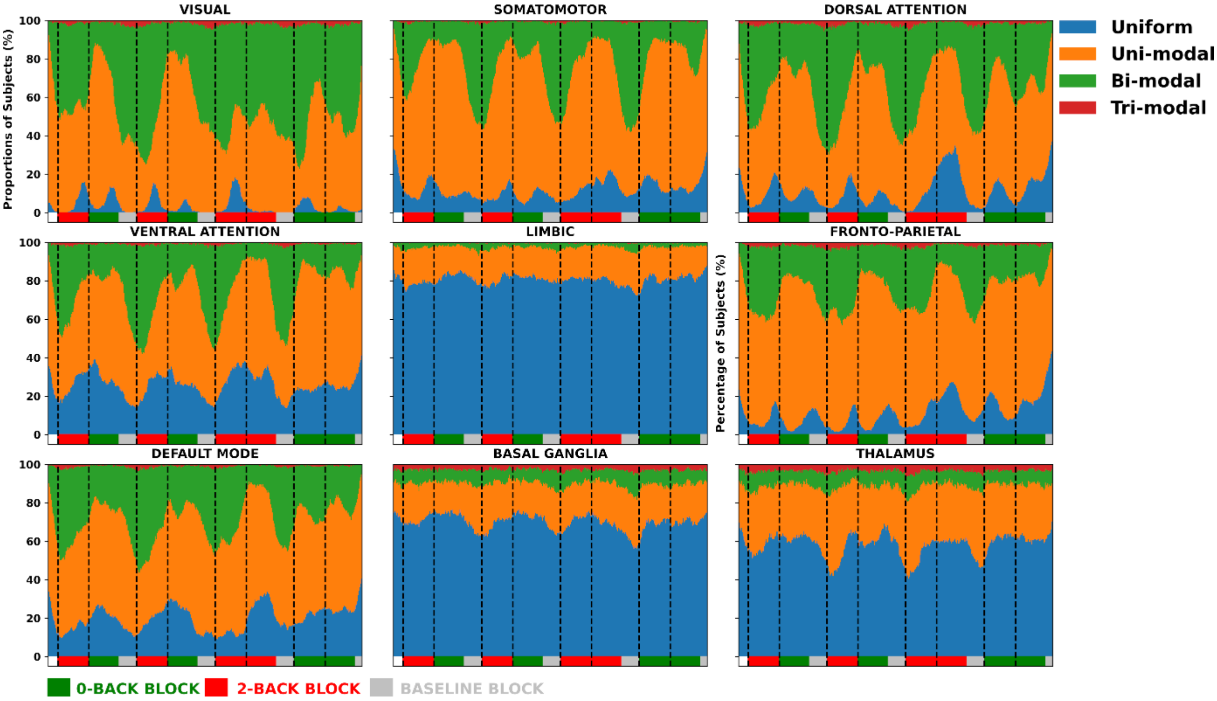


***Supplementary Figure S1**. Replicability results (working memory left-right (LR) phase encoding gradient, slow VMD mode). Group-level distributions of within-network phase organization estimated with the vMMM during the working memory task. For each network and time point, the y-axis shows the proportion of participants whose phase ensemble was classified as uniform, unimodal, bimodal, or trimodal. Task-block and baseline intervals and the color assigned to each model class are indicated in the figure.*

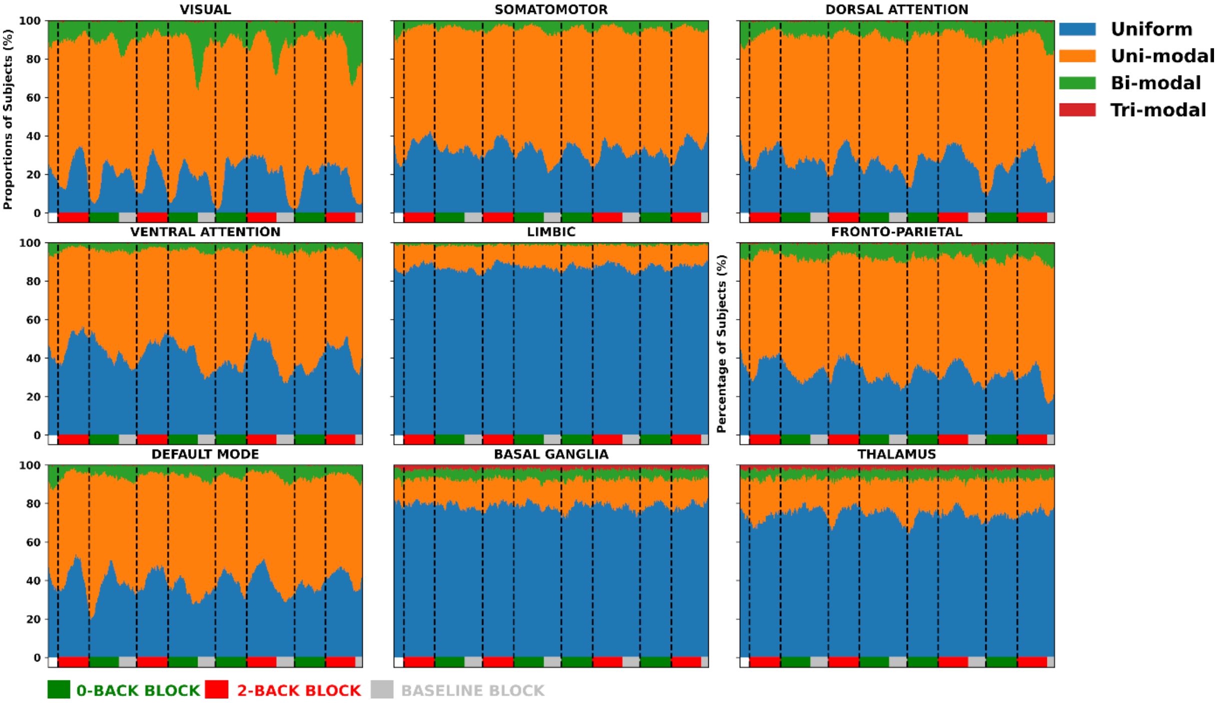


***Supplementary Figure S2**. Fast VMD mode results in the ‘RL’ dataset. Group-level distributions of within-network phase organization estimated with the vMMM during the working memory task. For each network and time point, the y-axis shows the proportion of participants whose phase ensemble was classified as uniform, unimodal, bimodal, or trimodal. Task-block and baseline intervals and the color assigned to each model class are indicated in the figure.*

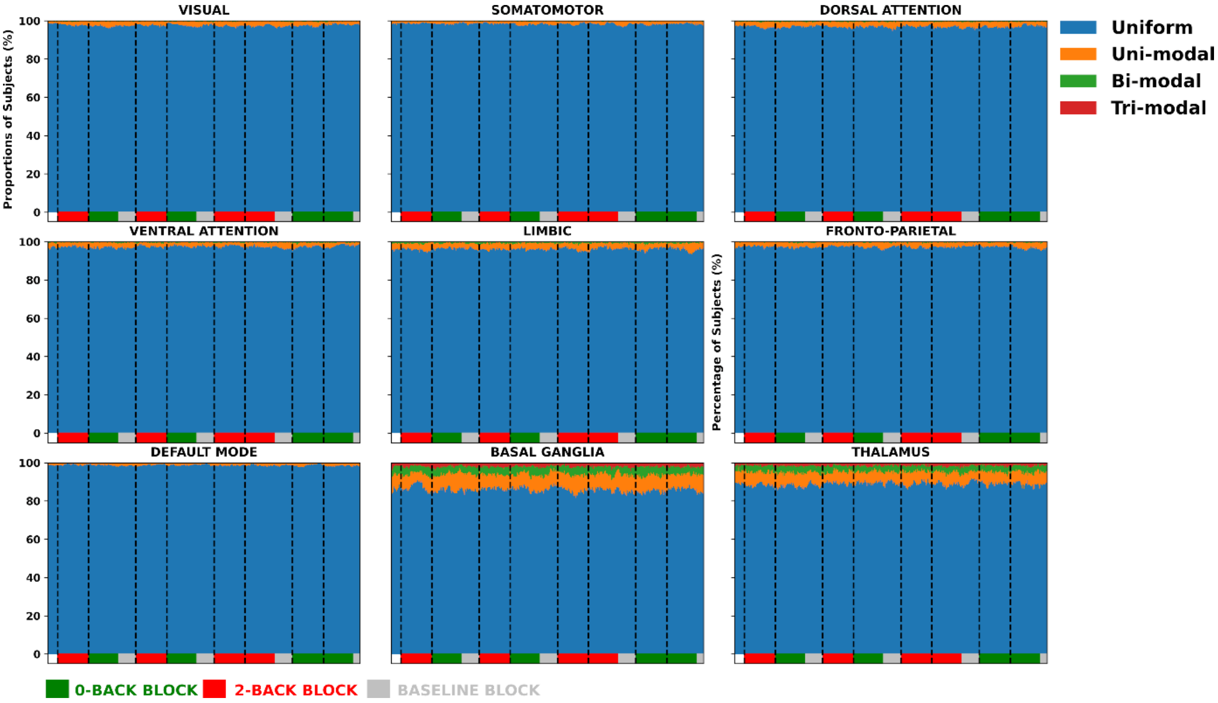


***Supplementary Figure S3**. Group-level distributions of within-network phase organization estimated with the vMMM for surrogate data (slow VMD mode). For each network and time point, the y-axis shows the proportion of participants whose phase ensemble was classified as uniform, unimodal, bimodal, or trimodal. Task-block and baseline intervals and the color assigned to each model class are indicated in the figure.*

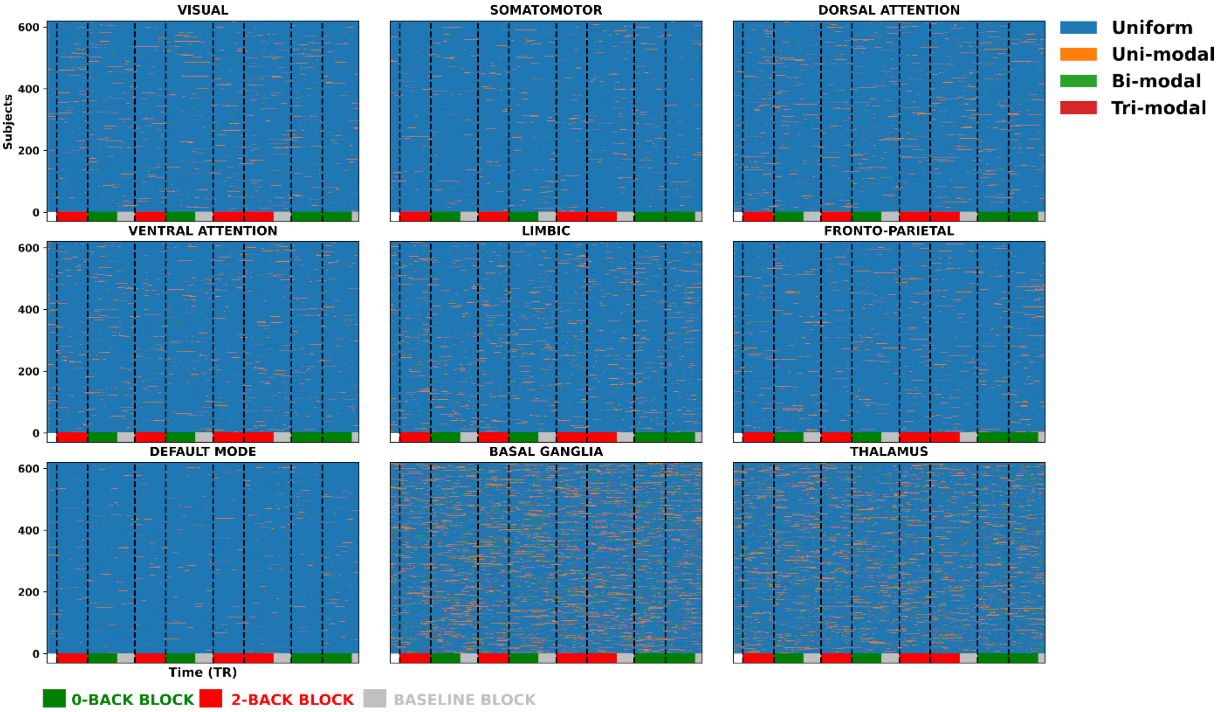


***Supplementary Figure S4**. Participant-level within-network phase-organization classes estimated with the vMMM for surrogate data (slow VMD mode). Rows represent individual participants, and columns represent successive fMRI time points. Colors indicate whether the phase ensemble at each network-time-point combination was classified as uniform, unimodal, bimodal, or trimodal. Task-block and baseline intervals are indicated in the figure.*

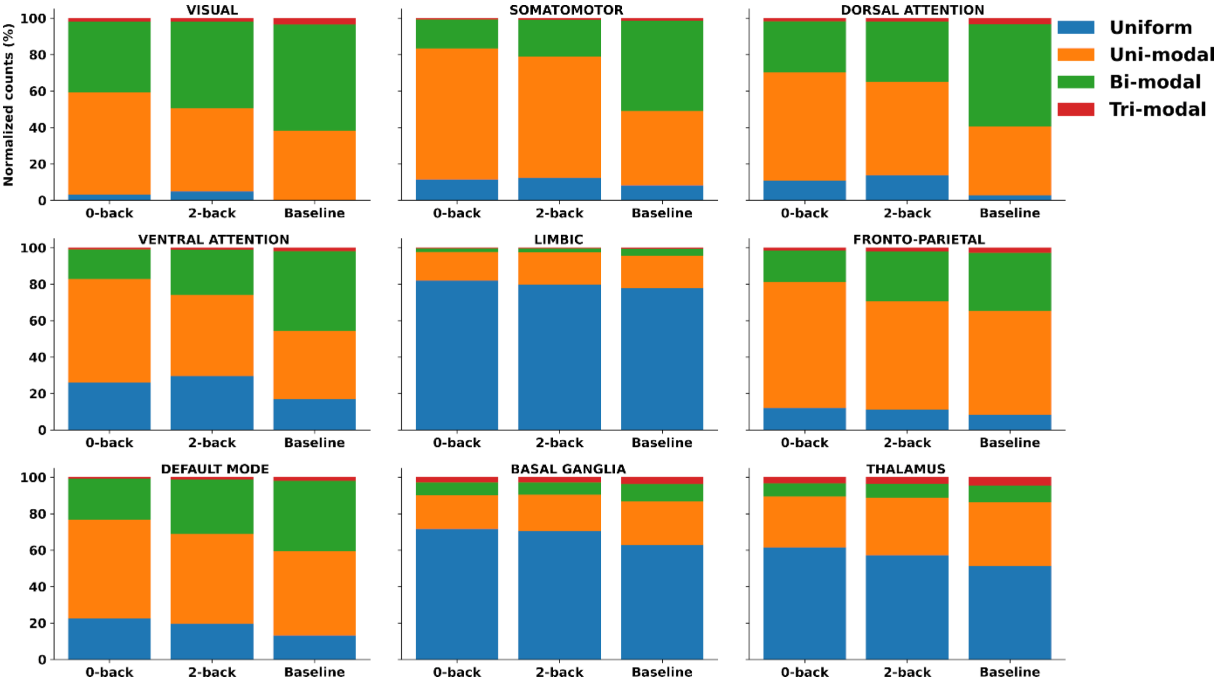


***Supplementary Figure S5**. Replicability results (working memory left-right (LR) phase encoding gradient, slow VMD mode). Within-network phase-organization classes estimated with the vMMM during the working memory task (slow VMD mode) sorted by task (0-back, 2-back and baseline).*

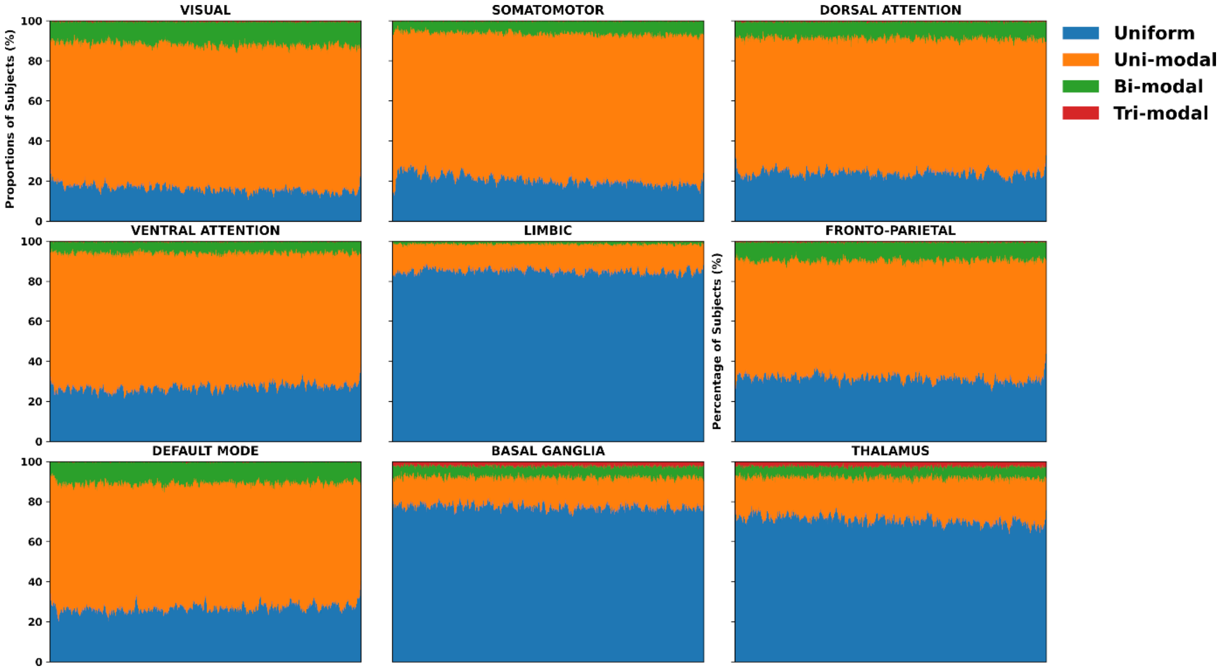


***Supplementary Figure S6**. Fast VMD mode results for resting-state. Group-level distributions of within-network phase organization estimated with the vMMM during resting-state. For each network and time point, the y-axis shows the proportion of participants whose phase ensemble was classified as uniform, unimodal, bimodal, or trimodal.*

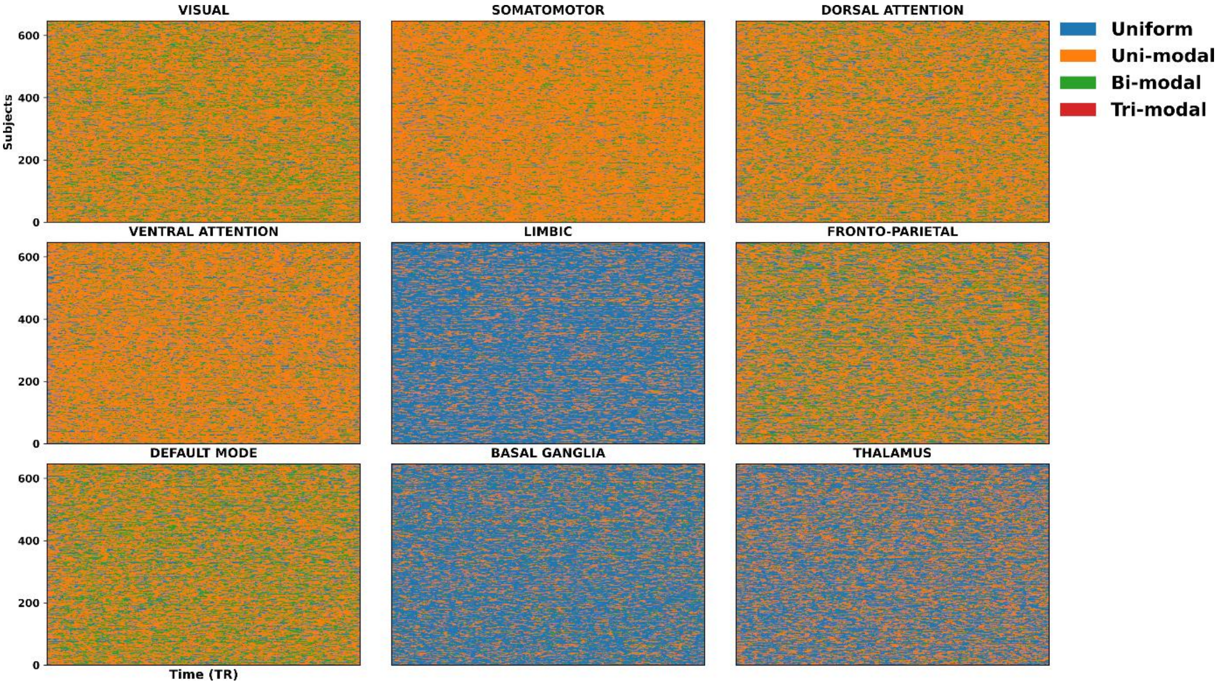


***Supplementary Figure S7**. Participant-level within-network phase-organization classes estimated with the vMMM for resting-state fMRI data (slow VMD mode). Rows represent individual participants, and columns represent successive fMRI time points. Colors indicate whether the phase ensemble at each network-time-point combination was classified as uniform, unimodal, bimodal, or trimodal. Task-block and baseline intervals are indicated in the figure.*
